# PtNP/GOx-Functionalized on Organic Electrochemical Transistor for Glucose Sensing

**DOI:** 10.64898/2026.12.22.776231

**Authors:** Fahian Mahmud, Alejandro Bello, Mohamed Ahmed, Ashok Kumar, Abijeet Singh Mehta, Hyung Jin Jung, Dilip K. Panda, Vinay Budhraja

## Abstract

Screen-printed organic electrochemical transistors (OECTs) offer a scalable platform for converting biochemical reactions into electrical signals. In this study, glucose-sensing OECTs are fabricated on flexible polyethylene terephthalate substrates with an additively engineered PEDOT channel and a carbon gate modified with platinum nanoparticles (PtNPs) and glucose oxidase. Electrical and electrochemical responses were investigated in phosphate-buffered saline over glucose concentrations of 10⁻⁹–10⁻² M using output and transfer characteristics, gate-pulse measurements, cyclic voltammetry, and electrochemical impedance spectroscopy. Increasing glucose concentration produced systematic transfer-curve shifts and changes in drain current, with a logarithmic current sensitivity of 13.81 µA per decade and a voltage-shift sensitivity of approximately 67.8 mV per decade. Concentration-dependent variations in voltametric current and impedance were consistent with changes in the electrochemical response of the functionalized sensing interface. Interference experiments using fructose, acetaminophen, uric acid, and ascorbic acid showed a preferential response to glucose, although glucose–interferent mixtures altered the transistor and electrochemical responses. Using a screen-printed OECT, these results demonstrate glucose-dependent transduction and enable future development of the platform through reproducibility studies, analytical validation, and biofluid testing.

**Visual Abstract:** 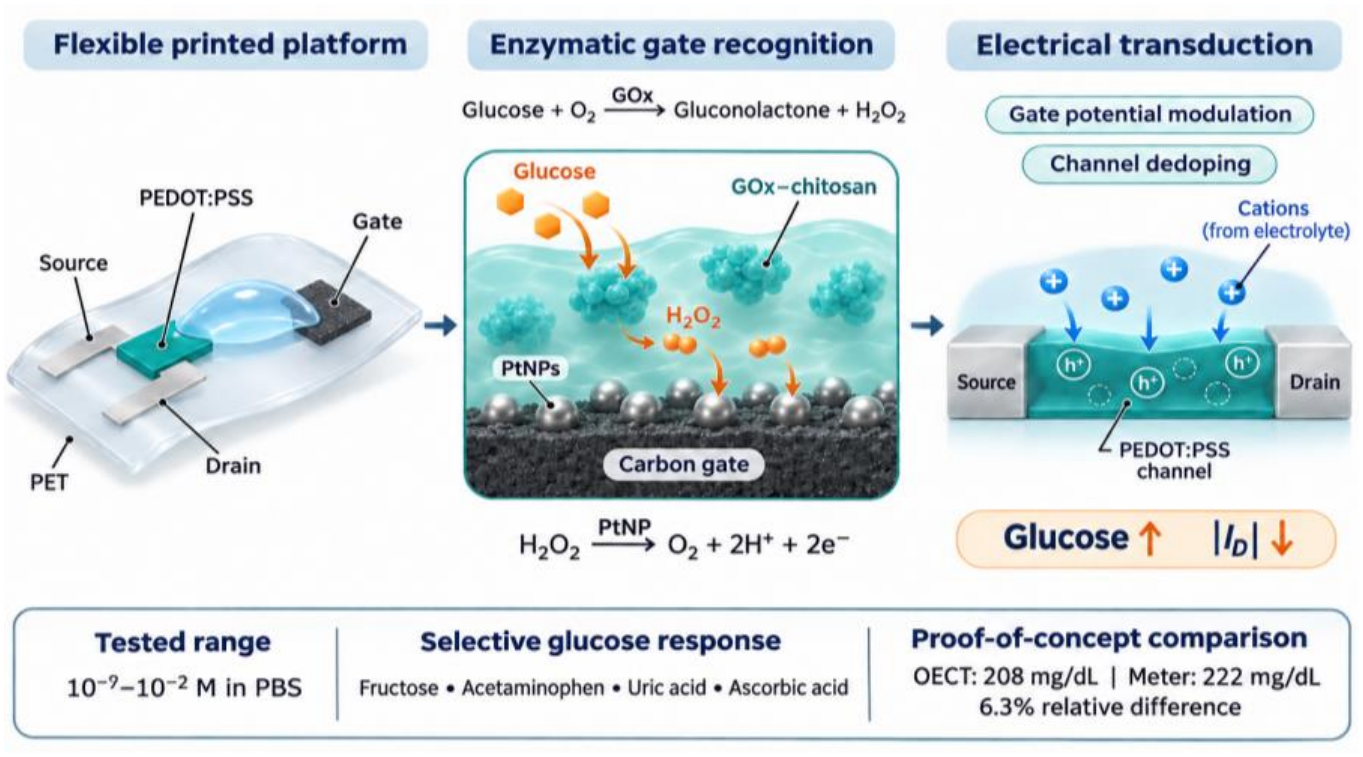

## 1. INTRODUCTION

Monitoring glucose levels is a fundamental component of diabetes management, as it is necessary to assess glucose fluctuations and adjust therapeutic strategies on a timely basis in order to maintain effective glycemic control [1], [2], [3]. Self-monitoring based on intermittent capillary blood measurements provides only discrete snapshots of glucose levels, whereas continuous glucose monitoring provides a temporal view of glycemic variations and is increasingly being used in diabetes care [4], [5]. Parallel to this, advances in flexible electronics, electrochemical biosensing, and wearable technologies have led to the development of sensing platforms for the analysis of biochemical markers in real time or near real time [6], [7], [8], [9]. In particular, wearable biofluid sensing systems have demonstrated the feasibility of combining glucose detection with flexible substrates, on-body sampling, signal processing, and wireless data transmission, emphasizing their potential for personalized and continuous health monitoring [7], [8], [9].

Among emerging bioelectronic sensing technologies, organic electrochemical transistors (OECTs) offer low-voltage operation, high signal amplification, and coupled ionic–electronic transport[10] [11]. Electrolyte ions penetrate the channel volume and modulate its doping state and conductivity, enabling high transconductance and sensitive transduction of biochemical reactions at the gate/electrolyte interface [12]. In enzyme-functionalized OECT biosensors, poly(3,4-ethylenedioxythiophene)(styrene sulfonate) (PEDOT) is widely used because it is high in conductivity, solution processable, and compatible with aqueous electrolytes [13], [14], [15] [16], [17], [18].

Based on these advantages, OECTs have been explored for enzymatic glucose sensing, where glucose oxidase (GOx) is commonly used to convert glucose into electrochemically detectable products [19], [20], [21]. In early studies, GOx-based OECTs were shown to detect glucose by modulating the PEDOT:PSS channel current, whereas later studies improved the catalytic processing of H_2_O_2_ generated enzymatically and increased sensor sensitivity by using platinum and modified platinum nanoparticle gate electrodes [19], [20], [21], [22]. Additionally, recent studies have explored flexible substrates, nanostructured gate materials, and printed device architectures that are compatible with wearable glucose monitors to improve their portability, selectivity, and compatibility [23].

Despite these advances, translating OECT-based glucose sensors from laboratory demonstrations to scalable and practical deployment remains a challenge. In many reported devices, the electrodes are lithographically patterned, the substrates are rigid, the structures are complex, or the gates are modified in a relatively complex way, which increases fabrication complexity and limits production of large-area devices [24], [25], [26]. Recent studies have therefore increasingly explored printed and flexible OECT architectures to improve scalability, mechanical flexibility, and compatibility with wearable sensing platforms [26], [27], [28]. In addition, practical glucose sensing requires reliable selectivity under electroactive interferences as well as stable electrochemical transduction and quantitative validation under realistic measurement conditions [29], [30] (Fig. 1a). The consideration of these factors motivates the development of printable and flexible OECT platforms that combine scalable fabrication with enzymatic specificity, multimodal electrochemical characterization, and practical concentration validation.

**Fig. 1.**
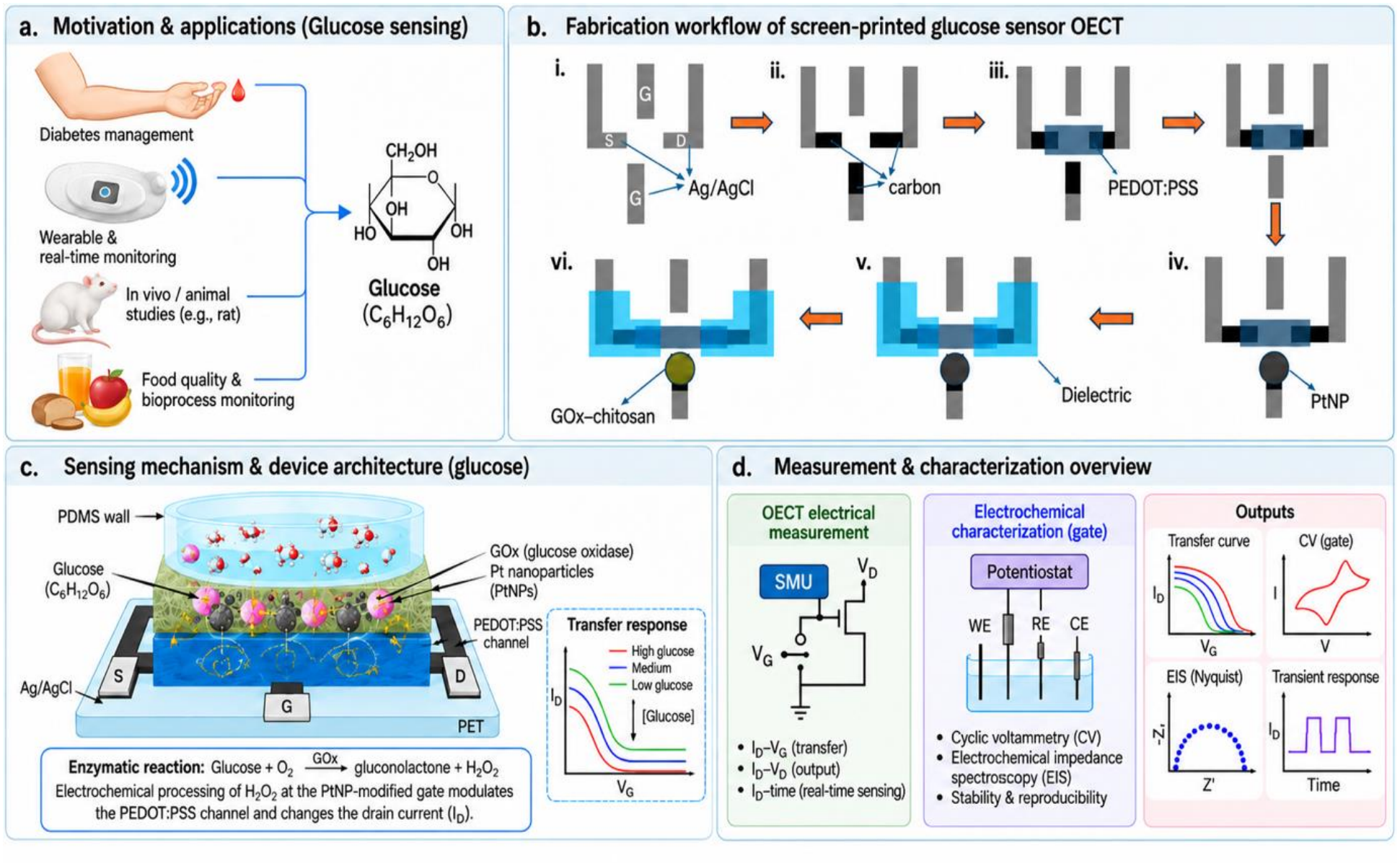
Schematic overview of the screen-printed glucose sensing OECT platform. (a) Motivation and representative applications of glucose sensing. (b) Fabrication workflow of the screen-printed glucose sensor OECT. (c) Sensing mechanism and device architecture of the glucose sensor. (d) Measurement and characterization overview, including electrical and electrochemical evaluation.

This work presents a screen-printed OECT platform for glucose sensing on a flexible PET substrate, integrating Ag/AgCl electrodes, a carbon gate, and an additively engineered PEDOT:PSS channel. Based on previous studies of PEDOT:PSS formulation and printed OECT performance, the channel material was engineered using polyethylene glycol (PEG), Tween 80 (T80), and D-sorbitol additives to improve printability and electrochemical performance [31], [32]. Our group has also previously demonstrated screen-printed OECT architectures for ion-selective sensing[33], providing a foundation for extending this fabrication approach toward enzymatic biosensing[34]. In the present device, the carbon gate was functionalized with PVP-capped Pt nanoparticles and a GOx–chitosan recognition layer to enable enzymatic glucose detection. The resulting sensor was evaluated over a broad glucose concentration range of 10⁻^9^–10⁻² M using output and transfer characteristics, transient current measurements, cyclic voltammetry, and electrochemical impedance spectroscopy. We systematically examined selectivity against fructose, acetaminophen, uric acid, and ascorbic acid using individual interferents and 1:1 mixtures of glucose and interferents. In addition, the sensor’s quantitative capability was evaluated by comparing it directly with a commercial glucose meter using an unknown glucose sample. This work establishes a flexible OECT sensing framework for glucose detection by combining scalable screen printing, additively engineered PEDOT:PSS, PtNP-assisted enzyme recognition, multimodal electrochemical characterization, interference analysis, and proof-of-concept comparison with a commercial glucose meter. Additionally, the platform provides a foundation for the development of wearable and bioelectronic glucose monitoring technologies, including implantable and long-term healthcare systems [35].

## 2. Experimental Details

The glucose sensing OECT was fabricated on a polyethylene terephthalate substrate using a sequential multilayer screen-printing process, as illustrated in Fig. 1b. Ag/AgCl electrodes defining the source, drain, gate, and electrical contact regions were first screen printed onto the PET substrate and cured on a hot plate at 120 °C for 15 min. A carbon layer was subsequently screen printed over the designated Ag/AgCl regions and cured under the same conditions at 120 °C for 15 min.

The PEDOT:PSS channel was then screen printed between the source and drain electrodes using commercially available S V4 STAB PEDOT:PSS. Using our previous comparative studies of PEDOT:PSS formulations containing D-sorbitol, Tween 80, and polyethylene glycol (PEG), we selected an additive-engineered formulation with PEG in order to improve the printability and electrochemical performance of the glucose-sensing OECT [31], [32]. The printed PEDOT:PSS layer was thermally annealed on a hot plate at 130 °C for 30 min to form the active mixed ionic and electronic conducting channel.

### 2.1 Platinum Nanoparticle Modification of Gate

A two-step surface conditioning and PtNP deposition procedure was used to enhance the catalytic activity of the carbon gate electrode. The fabricated device was first immersed in a 1% conditioner solution for 5 min at 60 °C. Following the conditioning step, PVP capped PtNP solution was deposited onto the carbon gate by drop casting, and the device was maintained at 40 °C for 30 min to promote formation of the PtNP modified sensing interface[24]. After PtNP deposition, the functionalized gate was exposed to UV ozone treatment for 10 min. Prior to enzyme immobilization and dielectric processing, the PtNP modified surface was cleaned and activated. The depositing of PtNP was conducted without the application of any external electrochemical bias.

### 2.2 Preparation and Immobilization of GO_x_ Chitosan

A chitosan solution was prepared by dissolving 50 mg of chitosan in 10 mL of 50 mM acetic acid solution. The mixture was stirred for 1 h until a homogeneous chitosan solution was obtained. Separately, the glucose oxidase solution was prepared in phosphate buffered saline. Equal volumes of the GOx and chitosan solutions were then mixed, and the resulting GOx chitosan mixture was sonicated for 20 min before use [24], [36]. For enzyme immobilization, 10 µL of the GOx chitosan mixture was drop cast onto the PtNP modified carbon gate. In order to facilitate the drying and stabilization of the deposited sensing layer on the gate surface, the functionalized devices were stored at 4 °C overnight. In order to achieve the gate architecture, carbon electrodes modified with PtNPs and GOx chitosan sensing layers overlaid on carbon electrodes were used [37].

### 2.3 Materials

The organic semiconductor poly(3,4 ethylenedioxy thiophene): poly (styrene sulfonate) (PEDOT: PSS, S V4 STAB, Ossila) was used as the active channel material. Ag/AgCl conductive ink and carbon conductive ink were obtained from Sigma Aldrich and used to define the source, drain, and gate structures. Commercial dielectric encapsulation ink was used to isolate the conductive tracks while maintaining access to the active channel and gate regions. Glucose oxidase (GOx), chitosan, phosphate buffered saline (PBS), and glucose were used for biochemical functionalization and sensing measurements. Polyvinylpyrrolidone capped platinum nanoparticles (PVP capped PtNPs) were used to modify the gate electrode and enhance its electrocatalytic activity. A 1% surface conditioner solution was used before PtNP deposition. Glucose solutions were prepared in 1× PBS at pH 7.4. Acetaminophen, ascorbic acid, fructose, and uric acid were used as interfering species during selectivity measurements.

Glucose sensing experiments were performed using concentrations from 10^−9^ - 10^−2^M prepared in 1× PBS at pH 7.4. The same PBS medium was used throughout the electrical and electrochemical measurements to maintain a consistent ionic environment (Fig. 1d). Sensor selectivity was evaluated against acetaminophen, ascorbic acid, fructose, and uric acid. Interference measurements were performed using the individual interfering species and 1:1 mixtures containing 10^−4^M glucose and the corresponding interferent. These conditions are consistent with the selectivity datasets included in the experimental results.

## 3. RESULTS AND DISCUSSION

SEM was performed as described previously[14], [38], [39], [40], [41]. The data revealed distinct surface morphologies across the printed OECT layers (Fig. S1). The Ag/AgCl and carbon layers exhibited rough, heterogeneous surfaces consistent with particulate inks, whereas PEDOT: PSS formed a compact, continuous film. The GOx–chitosan-functionalized surface showed a continuous coating with localized features and pores, suggesting coverage of the carbon gate. EDS analysis indicated approximately 66.4 wt% C, 16.9 wt% O, 16.2 wt% N, and 0.5 wt% Na. This composition is consistent with the organic sensing layer and underlying carbon electrode, with trace sodium potentially originating from residual PBS.

### 3.1 Electrical Characteristics and Glucose Sensing Performance

Electrical characterization of the glucose sensing OECT was performed using a Keithley 4200A semiconductor parameter analyzer. Fig. 2b. presents the output characteristics of the glucose sensing OECT. The measurements were performed using the same OECT device, with the drain voltage (*V_D_*) swept from 0 to −1.4V while the gate voltage (*V_G_*) was varied from 0 to 1.0 V in 0.1 V increments (Fig. S2.). Distinct gate dependent modulation of the drain current was observed over the entire glucose concentration range, confirming stable transistor operation after functionalization of the carbon gate with PtNPs and GOx chitosan.

**Fig. 2.**
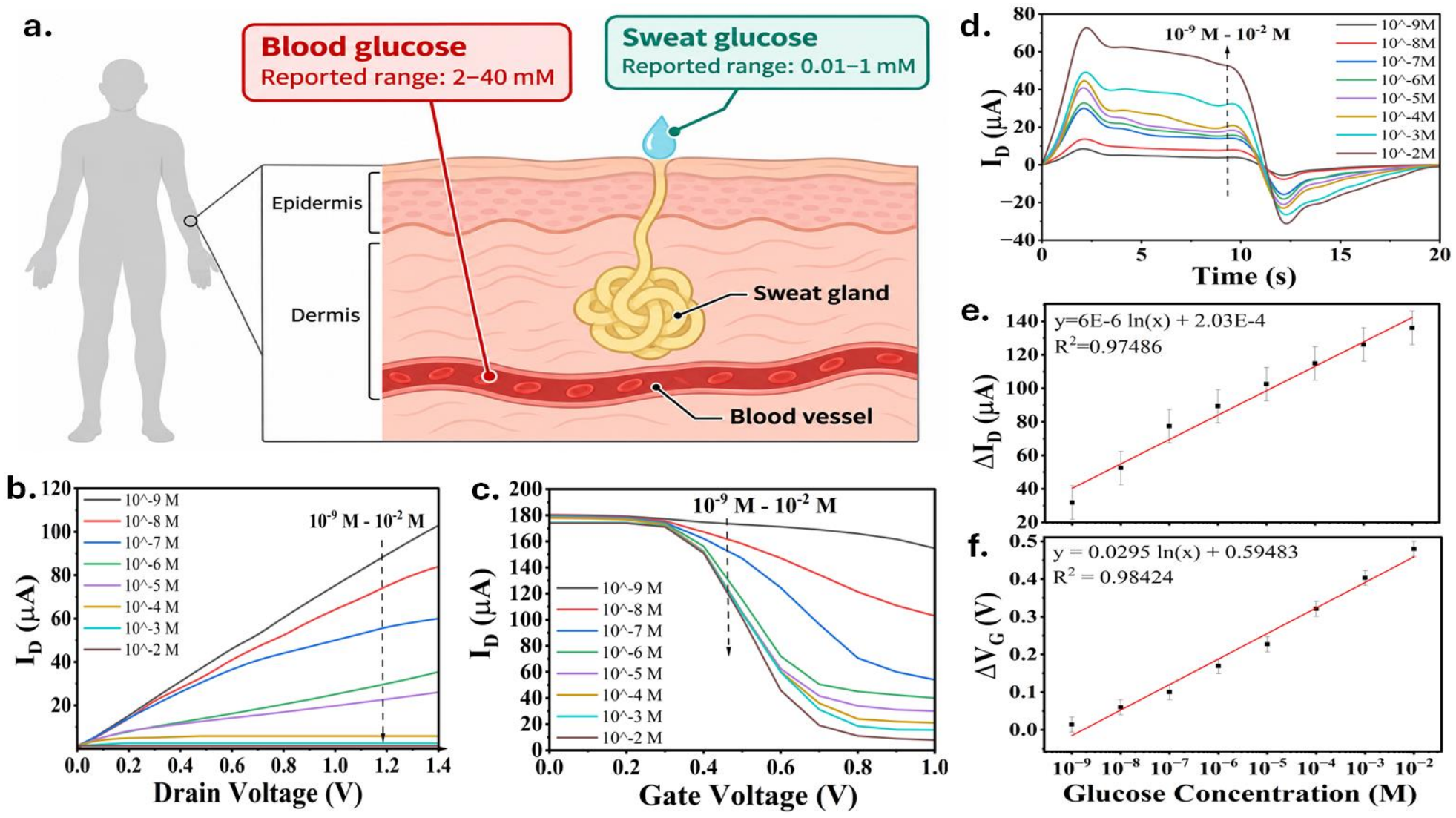
Electrical characterization of the GOx–chitosan/PtNP-functionalized glucose-sensing OECT. (a) Schematic illustrating blood and sweat glucose monitoring, with representative glucose concentration ranges. (b) Output characteristics and (c) transfer characteristics measured at different glucose concentrations. (d) Transient drain-current response to gate-voltage pulses between 0 and 1 V. Calibration plots showing (e) the drain-current change, ΔI_D_, and (f) the transfer-curve voltage shift, ΔV_G_, as functions of glucose concentration, with corresponding logarithmic fits.

For all glucose concentrations, the magnitude of the drain current decreased progressively as a more positive gate voltage was applied. The observed behavior is characteristic of a PEDOT: PSS OECT that works in a depletion mode, where a positive gate potential promotes ionic penetration into the PEDOT: PSS channel and electrochemical dedoping [16], [17]. The resulting reduction in hole density decreases the channel conductivity and therefore suppresses the magnitude of the drain current. The systematic separation between the output curves at successive *V_G_*values demonstrate effective electrochemical control of the PEDOT: PSS channel throughout the investigated glucose concentration range.

Fig. 2c. shows the transfer characteristics of the PtNP/GOx-gated PEDOT: PSS OECT after exposure to glucose from 10^−9^ to 10^−2^ M. All curves show the depletion-mode behaviour of PEDOT: PSS: the channel conducts at *V_G_* = 0 and is progressively de-doped as positive gate bias drives electrolyte cations into the film. Additionally, as glucose concertation increases the curves shift systematically towards lower gate voltage [17], [22], [24].

The transient response of the PtNP/GOx–chitosan-gated OECT was evaluated by applying a gate-voltage pulse between 0 and 1 V with a period of 20 s and a duty cycle of 50%, corresponding to 10 s at each voltage level. As shown in Fig. 2d., all eight glucose concentrations exhibited a similar switching profile, with concentration-dependent response amplitudes. Following application of the positive gate pulse, the plotted response increased rapidly, reaching approximately 80–90% of its plateau value within 3 s. The response approached a plateau approximately 4 s after pulse onset and remained comparatively steady until the gate voltage returned to zero at 10 s. It subsequently decreased toward its initial level by approximately 12 s.

These switching dynamics are consistent with interfacial charging and ionic redistribution within the PEDOT: PSS channel [16], [17]. Application of a positive gate bias promotes cation uptake and electrochemical dedoping of PEDOT, decreasing the channel conductivity and drain-current magnitude. When the gate bias returns to zero, ionic redistribution and channel redoping allow the current to recover. The transient measurements therefore indicate recovery following removal of the gate pulse under the investigated conditions. These measurements characterize electrical switching at fixed glucose concentrations rather than the response time following a change in glucose concentration.

A clear concentration dependent change in the output characteristics was also observed. At a fixed *V_G_*and *V_D_*, the magnitude of *I_D_* progressively decreased as the glucose concentration increased from 10^−9^ to 10^−2^M. This trend was apparent at *V_G_* = 1.0V and *V_D_* = −1.4V, the drain current followed the concentration dependent order 10^−9^ > 10^−8^ > 10^−7^ > 10^−6^ > 10^−5^ > 10^−4^ > 10^−3^ > 10^−2^M in terms of current magnitude. At the same time, the corresponding change in drain current, Δ*I_D_*, increased with increasing glucose concentration (Fig. 2e.), indicating progressively stronger modulation of the OECT channel by the glucose dependent reaction occurring at the functionalized gate.

This shift is the expected signature of the catalytic gate. GOx oxidizes glucose to gluconolactone and *H*_2_*O*_2_,

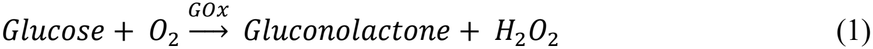

PtNP catalyze the oxidize of hydrogen peroxide at gate electrode:

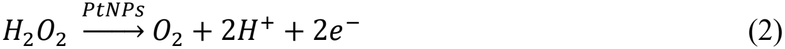

The electrons released by this reaction are transferred to the gate, changing the potential drop across the gate/electrolyte double layer[22], [24]. When this modulation drives channel reduction, electrolyte cations enter the PEDOT: PSS channel to compensate the negatively charged PSS groups:

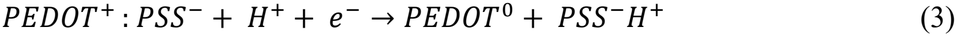

The channel responds to the electrolyte potential alone, so Faradaic contribution enters the effective gate voltage as

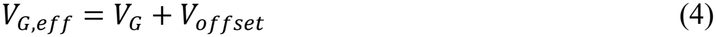

furthermore,

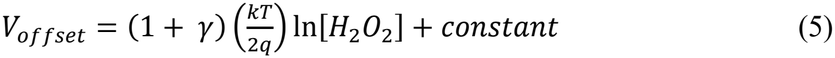

Here 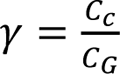 is the ratio of the channel (*C_c_*) and gate capacitances (*C_G_*). The gate and channel capacitance form a capacitive divider, so a larger *C_c_* relative to *C_G_* amplifies the potential change that reaches the channel[21].

The measured shifts follow this form, Fig. 2f. plots Δ*V_G_*, the shift of the transfer curves relative to 10^−9^ M, against glucose concentration. The Δ*V_G_* = 0.0295 ln(x) + 0.59483 (R² = 0.98424), which corresponds to ≈67.83 mV per decade. The Nernstian slope for a two-electron reaction at 25 °C is 29.6 mV per decade, so the measure slop is ≈2.29 time larger. Setting 1 + γ = 2.29 gives γ ≈ 1.29. This analysis also assumes that [H₂O₂] scales linearly with glucose concentration[42]. It should therefore be regarded as a model-dependent estimate rather than an independently measured capacitance ratio. The drain-current response follows the same trend. Fig. 2e. plots Δ*I_D_*, (defined as the change in *I_D_* at *V_G_*= 0.5 V), against glucose concentration. Δ*I_D_* is also linear in ln(C): Δ*I_D_*= 6E-6 ln(x) + 2.03E-4 (R² = 0.97486), a sensitivity of 13.81 µA per decade. Because the channel current is set by the electrolyte potential alone, the Nernst-type potential shift at the gate is transduced directly into *I_D_*. Where *I_D_* varies approximately linearly with *V_G_*, this preserves the logarithmic dependence on concentration. The two calibrations therefore reflect a single mechanism, read out as a voltage shift (Δ*V_G_*) and as a current change (Δ*I_D_*).

### 3.2 Electrochemical Characteristics

The cyclic voltammetry (CV) and the electrochemical impedance spectroscopy (EIS) were used to investigate the electrochemical response associated with the GOx–chitosan/PtNP-functionalized sensing interface. These measurements complement the transfer and transient characteristics by examining electrochemical behavior that contributes to glucose-dependent modulation of the OECT channel. The Fig. 3a. shows the measurement setup, while Fig. 3b and 3d illustrate the electrode connections used for CV and EIS, respectively. Interpretation of these measurements depends on the electrode configuration and the interfaces included in the measured current path.

**Fig. 3.**
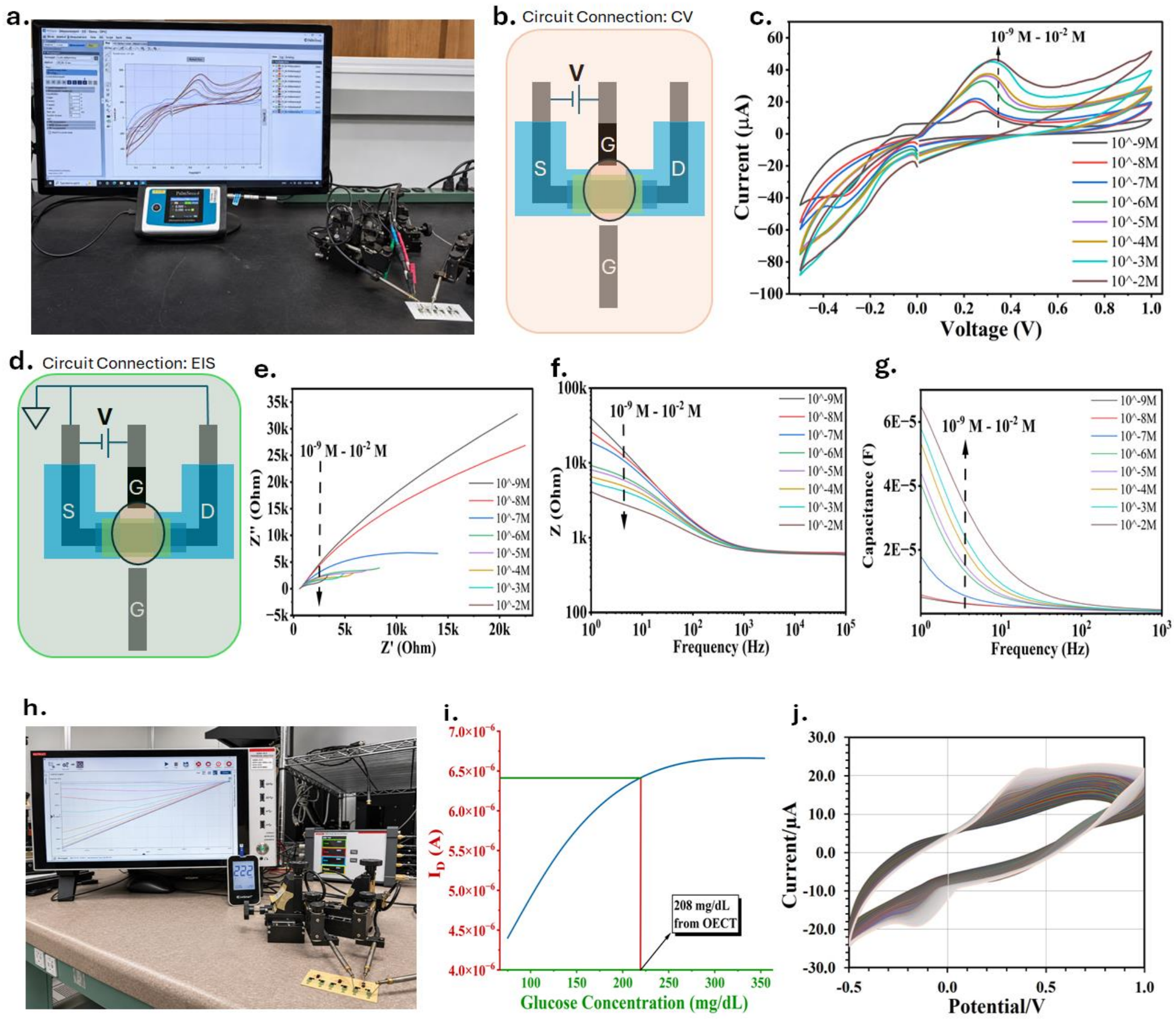
Electrochemical characterization and proof-of-concept glucose measurement (a) Photograph of the electrochemical measurement setup. (b) Electrode connection schematic for cyclic voltammetry and (c) cyclic voltammograms at glucose concentrations ranging from 10⁻⁹ to 10⁻² M. (d) Electrode connection schematic for electrochemical impedance spectroscopy. Corresponding (e) Nyquist plots, (f) impedance magnitude spectra, and (g) capacitance spectra at different glucose concentrations. (h) Photograph of the measurement setup used to compare an unknown glucose sample with a commercial glucose meter. (i) Comparison of glucose measurement from commercial meter with OECT. (j) Stability analysis using Cyclic Voltammetry upto 200 cycles.

Fig. 3c. presents the cyclic voltammograms measured over glucose concentrations of 10⁻⁹–10⁻² M. Increasing glucose concentration generally increased the anodic current, with a prominent feature in the approximately 0.2–0.4 V region. Concentration-dependent changes were also observed during the reverse scan. Such changes can alter the potential distribution across the gate/electrolyte and channel/electrolyte interfaces, thereby modifying the effective gate voltage and the drain current. This interpretation is consistent with the transfer-curve shifts summarized in Fig. 2f and the volumetric electrochemical modulation of PEDOT: PSS discussed in previous OECT studies [16], [42]. Nevertheless, the present CV measurements do not independently quantify the gate capacitance or establish the magnitude of the interfacial potential shift.

EIS measurements provided complementary information about the concentration-dependent electrical response. Fig. 3e presents the Nyquist plots, Fig. 3f shows the impedance magnitude over 1–10⁵ Hz, and Fig. 3g shows the capacitance spectra over the displayed frequency range. The Nyquist spectra varied substantially with glucose concentration. The 10⁻⁹ and 10⁻⁸ M solutions exhibited the largest real and imaginary impedance components, whereas higher concentrations generally produced smaller responses. Several spectra did not form complete semicircles within the measured frequency window; therefore, their dimensions should not be interpreted directly as charge-transfer resistance.

The impedance magnitude spectra exhibited a corresponding concentration dependence (Fig. 3f). Lower glucose concentrations generally produced higher impedance at low frequencies, while the differences diminished as frequency increased. At high frequencies, the spectra approached a similar impedance magnitude. The impedance response arises from contributions associated with electrolyte resistance, interfacial charge transfer, nonideal double layer capacitance, and the electrochemical processes occurring within the GOx chitosan/PtNP modified gate[26], [43]. These observations indicate that the concentration-dependent differences were most pronounced in the slower electrical processes sampled at lower frequencies.

The capacitance spectra showed the complementary trend (Fig. 3g). Higher glucose concentrations generally exhibited larger low-frequency capacitance, and the capacitance decreased with increasing frequency for all solutions. The differences between concentrations became less pronounced at higher frequencies. These values should be interpreted according to the capacitance calculation method and measurement configuration, rather than assigned directly to the gate double-layer capacitance.

In combination, CV and EIS results demonstrate that the electrochemical response changes with glucose concentration. Observed trends indicate glucose-dependent changes in interfacial electrochemical activity and charge storage. Because the equivalent-circuit fitting was not performed, the contributions of electrolyte resistance, charge transfer, nonideal capacitance, and other processes were not quantitatively separated. Accordingly, the impedance results are discussed in terms of the overall measured response.

A preliminary comparison was also performed using an unknown glucose solution measured with a commercial LinkSun G-425-2V glucose meter and the fabricated OECT (Fig. 3h). The commercial meter indicated approximately 222 mg/dL, while conversion of the OECT drain-current response using the calibration relationship yielded an estimated concentration of approximately 208 mg/dL (Fig. 3i). The absolute difference was 14 mg/dL, corresponding to approximately 6.3% relative difference with respect to the commercial meter reading.

The evolution of the electrochemical response during repeated potential cycling was examined over 200 CV cycles (Fig. 3j). The voltammograms retained their overall shape, although changes in current magnitude and separation between successive traces were evident. These observations indicate that the device maintained an electrochemical response throughout the cycling experiment while undergoing changes that may reflect interfacial conditioning or drift. The cycling results therefore provide a preliminary assessment of electrochemical durability under the applied measurement conditions, rather than evidence of unchanged glucose sensitivity or long-term storage stability.

### 3.3 Selectivity Analysis

The selectivity of the GOx–chitosan/PtNP-functionalized OECT was investigated by comparing its responses to glucose, individual interfering species, and glucose–interferent mixtures. Fructose, ascorbic acid, acetaminophen, and uric acid were selected as potential interferents. Fig. 4a illustrates the proposed enzymatic recognition mechanism at the functionalized gate, while Fig. 4b summarizes the measurement design. The final glucose concentration should be maintained at 10⁻⁴ M in both the glucose-only solution and the mixed solutions to permit direct assessment of interference.

**Fig. 4.**
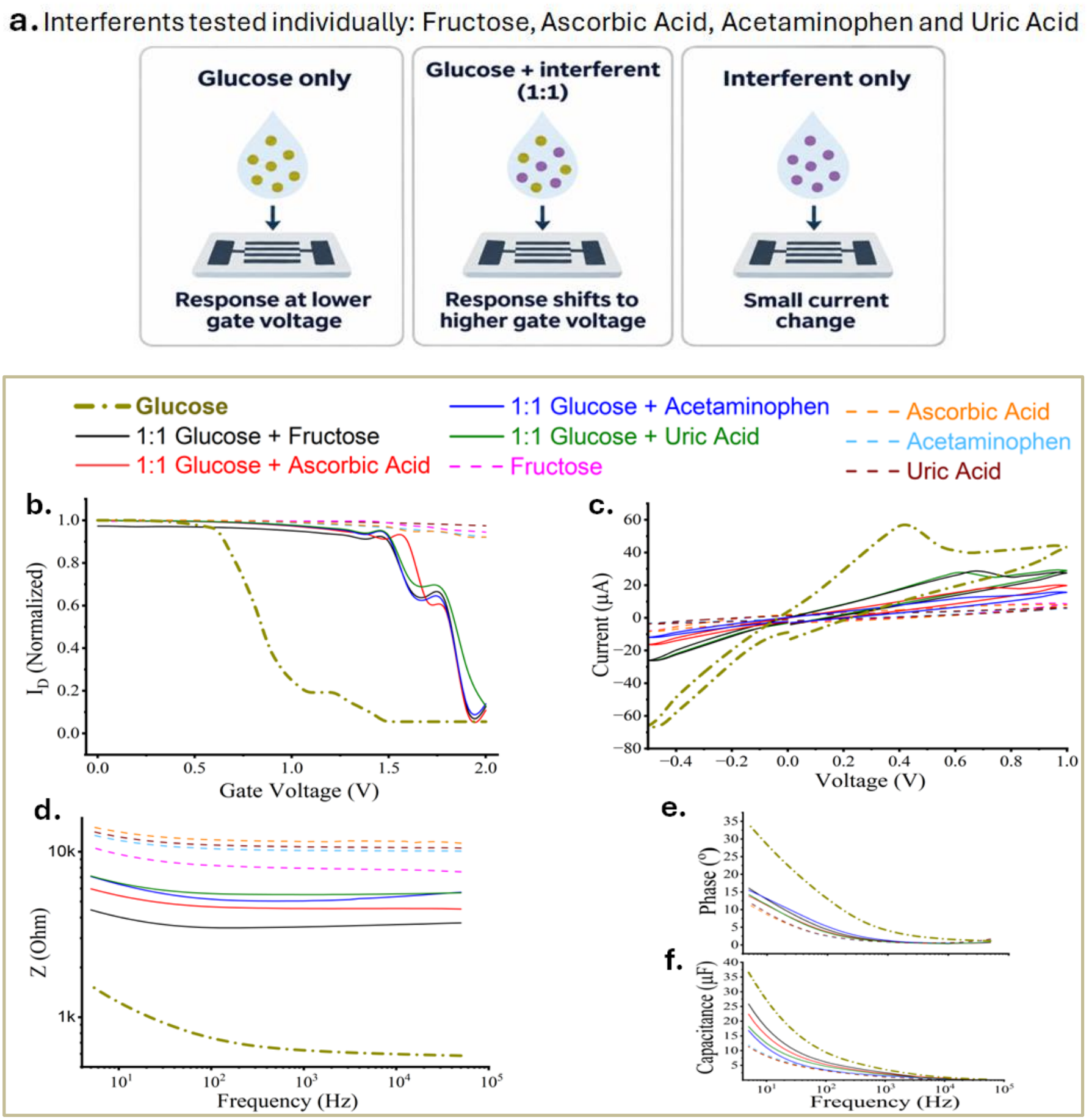
Selectivity evaluation of the GOx–chitosan/PtNP-functionalized OECT (a) Schematic comparison of the three test conditions: glucose alone, each interferent alone, and 1:1 mixtures of glucose with each interferent. (b) Normalized drain current as a function of gate voltage. (c) cyclic voltammograms, (d) Impedance magnitude as a function of frequency. (e) Phase angle (top) and (f) capacitance (bottom) as a function of frequency.

Cyclic voltammetry provided complementary information about the electrochemical response of the functionalized gate (Fig. 4c). Glucose alone exhibited the largest current response, with an anodic maximum of approximately 55–60 µA and a cathodic current approaching −65 to −70 µA. The individual interferents produced substantially smaller currents over the same potential range. All glucose-containing mixtures retained appreciable voltametric responses, although their current magnitudes were lower than those of glucose alone and varied with the interfering species. These observations are consistent with the transfer measurements: the functionalized device responds preferentially to glucose, while the presence of interferents modifies the magnitude and voltage dependence of the response.

The preferential glucose response is consistent with the proposed GOx-mediated sensing pathway. GOx catalyzes the oxidation of glucose in the presence of oxygen, generating gluconolactone and H₂O₂. At a suitable anodic potential, the generated H₂O₂ can undergo electrochemical oxidation at the PtNP-modified gate, contributing to the interfacial response that modulates the OECT channel current. Fructose is not the substrate targeted by this GOx-mediated pathway, whereas ascorbic acid, uric acid, and acetaminophen may contribute nonspecific electrochemical currents. Nevertheless, the voltammograms alone do not uniquely identify the reactions responsible for all observed features. Similarly, the lower currents measured in the mixtures cannot be assigned conclusively to competitive adsorption, altered mass transport, or other interfacial processes without additional control experiments. This substantial difference further supports the biochemical selectivity introduced by the GOx functionalized sensing layer[29], [37].

The impedance magnitude spectra also differentiated glucose from the tested interferents (Fig. 4d). Glucose alone exhibited the lowest impedance across the measured frequency range, whereas the individual interferents showed substantially higher values. The glucose-containing mixtures generally showed intermediate impedance magnitudes. As a result of this ordering, the electrical properties of the measured electrochemical system depend on analyte composition, and the glucose-associated response remains detectable in mixtures of analytes.

Fig. 4e and 4f presents the corresponding phase-angle and apparent-capacitance spectra respectively. Glucose alone exhibited the largest capacitance at low frequencies, while the individual interferents produced smaller values and the glucose-containing mixtures generally showed intermediate responses. Both quantities decreased toward higher frequencies, where the differences between solutions became less pronounced. These results provide an additional electrical distinction between glucose and the tested interferents. The reported capacitance should be interpreted according to the calculation method and measurement configuration, rather than assigned directly to the gate double-layer capacitance without further analysis. The much larger low frequency capacitive response observed for glucose indicates stronger interfacial polarization and capacitive behavior at the GOx chitosan/PtNP/electrolyte interface compared with the individual interfering species[26], [43].

Table 1 compares the sensing mechanisms, materials, sensitivities, limits of detection, and detection ranges of representative electrochemical and OECT-based glucose sensors. The screen-printed OECT developed in this work combines GOx-mediated glucose recognition at a PtNP-modified carbon gate with modulation of the PEDOT: PSS channel current, achieving a sensitivity of 13.81 µA per decade, a limit of detection of 1 × 10⁻⁸ M, and a detection range of 10⁻^9^–10⁻² M. Its reported detection limit is lower than those of the conventional electrochemical sensors listed and comparable to that of the graphene-gated OECT, although the PtNP-functionalized OECT reported by Tang et al. [44] exhibits a lower detection limit. Together with the selectivity results, these characteristics highlight the potential of the screen-printed platform for glucose sensing over a broad concentration range. Direct comparison of sensitivity values across the listed studies is limited by differences in readout methods, normalization, operating conditions, and calibration ranges. Likewise, comparisons of detection limits require consideration of the calculation methods and experimental validation used in each study.

**TABLE 1.** COMPARISON OF SENSING MECHANISM, MATERIALS, SENSITIVITY, LIMIT OF DETECTION, AND DETECTION RANGE OF REPRESENTATIVE ELECTROCHEMICAL AND OECT-BASED GLUCOSE SENSORS.

| Sensor Type / Readout | Transduction Mechanism | Sensing Material | Sensitivity | LOD (M) | Detection Range | Reference |
|---|---|---|---|---|---|---|
| Amperometric | Direct electron transfer of GOx and electrocatalytic glucose oxidation | GOx / highly ordered polyaniline nanotubes | 97.18 ± 4.62 µA mM<sup>−1</sup> cm<sup>−2</sup> | ≈3 × 10<sup>−7</sup> | 10<sup>−5</sup>–5.5 × 10<sup>−3</sup> M | [54] |
| Amperometric | GOx oxidation followed by electrochemical detection of H<sub>2</sub>O<sub>2</sub> | GOx / PtNP / mesoporous carbon / GCE | — | 1 × 10<sup>−6</sup> | 4 × 10<sup>−5</sup>–1.22 × 10<sup>−2</sup> M | [55] |
| Impedimetric | Glucose-dependent variation in faradaic charge-transfer resistance, Rct | Au / mercaptopropionic acid / GOx with PBQ mediator | 9.66 × 10<sup>−7</sup> Ω<sup>−1</sup> mM<sup>−1</sup> | 1.56 × 10<sup>−5</sup> | >2 orders of magnitude* | [56] |
| Amperometric | GOx-generated H<sub>2</sub>O<sub>2</sub> detected through Prussian-blue-mediated electrochemistry | GOx / AuNP / polytyramine / PB / screen-printed carbon electrode | — | 1 × 10<sup>−6</sup> | 10<sup>−6</sup>–10<sup>−3</sup> M | [57] |
| Screen-printed textile electrochemical biosensor | Enzymatic electrochemical glucose oxidation | Screen-printed textile electrode / GOx functionalization | 18.41 µA mM<sup>−1</sup> cm<sup>−2</sup> | — | 2 × 10<sup>−5</sup>–1 × 10<sup>−3</sup> M | [58] |
| Two-electrode portable glucometer | GOx reaction produces H<sub>2</sub>O<sub>2</sub>; current/conductivity modulation in hybrid PEDOT:PSS structure | Cu / Au / rGO / PEDOT:PSS / GOx / Nafion | 5.65 µA µM<sup>−1</sup>† | 1 × 10<sup>−6</sup> | 10<sup>−6</sup>–10<sup>−1</sup> M | [59] |
| voltammetric | Direct electrocatalytic glucose oxidation; square-wave voltammetry | Activated mesoporous carbon / cobalt phthalocyanine SP electrode | 22.3 µA mM<sup>−1</sup> | 2.74 × 10<sup>−5</sup> | 1 × 10<sup>−4</sup>–3.5 × 10<sup>−3</sup> M | [60] |
| amperometric sensor + portable potentiostat | GOx → H<sub>2</sub>O<sub>2</sub>; PB-mediated H<sub>2</sub>O<sub>2</sub> reduction at −0.10 V | GOx / porous PtNP / MWCNT / PEDOT / PB / SPCE | — | 2.5 × 10<sup>−6</sup> | 2.5 × 10<sup>−6</sup>–1.25 × 10<sup>−3</sup> M | [61] |
| OECT | GOx-generated H<sub>2</sub>O<sub>2</sub> modifies gate electrochemistry and modulates PEDOT:PSS channel current | PEDOT:PSS channel / Pt gate / GOx / PtNPs | — | ≈5 × 10<sup>−9</sup> | — | [44] |
| Graphene-gated OECT | GOx-mediated gate reaction amplified through OECT channel modulation | PEDOT:PSS / graphene or rGO / GOx / chitosan or Nafion | — | 1 × 10<sup>−8</sup> | 10<sup>−8</sup>–10<sup>−6</sup> M | [29] |
| Microfluidic OECT | GOx → H<sub>2</sub>O<sub>2</sub>; PtNP-catalyzed interfacial potential change alters effective gate voltage | PEDOT:PSS / Au / PVP-capped PtNP / GOx–CHIT | — | 1 × 10<sup>−7</sup> | — | [24] |
| Fully inkjet-printed OECT | Enzymatic gate reaction coupled with transistor amplification | PEDOT:PSS / printed graphene gate / GOx | 20% dec<sup>−1</sup> normalized sensitivity | 1 × 10<sup>−7</sup> | 3 × 10<sup>−5</sup>–5 × 10<sup>−3</sup> M | [26] |
| Screen-printed OECT — this work | GOx-generated H<sub>2</sub>O<sub>2</sub> modifies the PtNP/carbon gate interface, changing effective gating and PEDOT:PSS drain current | PET / Ag/AgCl / carbon / PtNP / GOx–CHIT / additive-engineered PEDOT:PSS | 13.81 µA per decade | 1 × 10<sup>−8</sup> | 10<sup>−9</sup>–10<sup>−2</sup> M | This work |

Overall, the transfer, CV, impedance, phase and capacitance measurements consistently support a preferential response to glucose relative to the individual interferents under the investigated conditions. However, the transfer-curve shifts and changes in electrochemical response observed in glucose–interferent mixtures demonstrate appreciable interference. This study shows that glucose and the individual interferents can be distinguished qualitatively, but quantitative interference analysis and replicate measurements need to be conducted to determine whether glucose determination in mixed solutions is accurate.

## 4. Conclusions

This work demonstrated a screen-printed organic electrochemical transistor for enzymatic glucose sensing that integrates screen-printed Ag/AgCl electrodes, a carbon gate, an additive-engineered PEDOT: PSS channel, and a PtNP/GOx–chitosan sensing interface on a PET substrate. The device exhibited clear glucose-dependent electrical and electrochemical responses over a broad concentration range of 10⁻^9^–10⁻² M, as confirmed through output and transfer characteristics, transient current measurements, cyclic voltammetry, and electrochemical impedance spectroscopy. Concentration-dependent modulation of the drain current, along with corresponding changes in the electrochemical response, indicate effective coupling between the enzymatic reaction and PEDOT:PSS channel. Selectivity studies against fructose, acetaminophen, uric acid, and ascorbic acid, including 1:1 glucose–interferent mixtures, showed that the device retained a distinct response toward glucose even in the presence of potentially interfering species. A proof-of-concept comparison with a commercial LinkSun glucose meter further demonstrated the quantitative capability of the sensor, with the OECT estimating 208 mg/dL for an unknown sample compared with 222 mg/dL measured by the commercial device, corresponding to a relative difference of approximately 6.3%. The combination of scalable screen printing, flexible device construction, additive-engineered PEDOT:PSS, PtNP-assisted enzymatic recognition, and multimodal characterization provides a practical route toward low-cost glucose sensing. In addition, the present results demonstrate the importance of combining transistor-level and electrochemical measurements for a better understanding of sensing mechanisms. The proposed platform provides a promising platform for future wearables, point-of-care systems, and bioelectronic glucose monitors. Such devices can also be used for other applications in wound healing, repair, therapeutics and cancer detection [39], [45], [46], [47], [48], [49], [50], [51], [52],

## Acknowledgements

The authors acknowledge institutional support from Northern Illinois University, ASM are supported by startup funds by the University of Texas Rio Grande Valley, research fellow year 2 seed award by the college of health professions, and Research Strategic Initiative Fund award by Division of Research UTRGV, and thank all collaborators who contributed insights during the preparation of this paper. Figures 1 a, c, d, 2 a and 4 a were modified using ChatGPT (OpenAI) based on author’s original figure and prompt.

